# Climatic predictors of reconstructed conception occurrence in white-tailed deer (*Odocoileus virginianus*) in a sub-evergreen tropical forest at 16N, Mexico

**DOI:** 10.64898/2026.12.19.775536

**Authors:** Óscar Domínguez-Galdámez, Said Cadena-Villegas, Luis Manuel Vargas-Villamil, César Cortez-Romero, Jesús Ramos-Juárez, Roberto de la Rosa-Santamaría, Paula Mendoza-Nazar

## Abstract

**Background and research aim:** Climatic variability can strongly shape reproductive timing in tropical ungulates, yet fine scale links between weather and estrus remain poorly quantified at low latitudes. We evaluated which short term climatic variables best predict monthly probability of reconstructed conception occurrence in captive white tailed deer (*Odocoileus virginianus*) at 16 N in southern Mexico, to inform climate-sensitive management of breeding programs and game ranches.

**Methods:** We analyzed 252 monthly observations from January 2001 to December 2021, derived from historical birth records and associated with 22 monthly climatic predictors. After exploratory consideration of Lasso, Ridge and Elastic Net, one class weighted Elastic Net specification (l1_ratio = 0.5, C ≈ 0.359381) was used for repeated stratified cross-validation (five folds, three repetitions), a 300 resample non parametric bootstrap, and descriptive full sample probability estimates. The temperature humidity index was included as a predictor; scaling was fitted within each cross validation training fold.

**Results:** Internal repeated cross-validation yielded mean ROC-AUC = 0.804, accuracy = 0.744 and Brier score = 0.180. Precision = 0.877 and recall = 0.746 refer to the model’s positive statistical class (months without reconstructed conception events). Wind speed and potential evaporation showed negative associations with reconstructed conception occurrence; sunshine duration and diffuse shortwave radiation showed positive associations. Bootstrap resampling showed substantial uncertainty for several smaller coefficients. Descriptive full-sample fitted probabilities reproduced the main seasonal pattern but showed limited correspondence with interannual variation in event counts.

**Conclusion:** Penalized modelling identified exploratory associations between climatic conditions and monthly reconstructed conception occurrence in low-latitude white tailed deer. Combining repeated cross-validation with bootstrap resampling provides complementary information about predictive discrimination and the sensitivity of climatic coefficients to the composition of the sample. These associations generate biological hypotheses rather than demonstrating causal mechanisms.

**Implications for conservation:** The seasonal patterns identified here could inform climate sensitive reproductive monitoring and the design of future management studies in tropical deer populations. Decisions based on predicted probabilities require local calibration and independent validation, particularly before application to other populations or future climatic conditions.

**Key policy insights:**

- Monitor sunshine duration, wind speed, evaporation rates and soil moisture to anticipate peaks in reconstructed conception occurrence and optimize breeding programs in UMAs.
- Implement water provision and moisture-retaining habitat management during droughts, since rainfall and plant-available soil moisture strongly influence monthly probability of reconstructed conception occurrence and reproductive success.
- Use the predictive climatic–reproductive model to schedule conservation and management interventions during months with high predicted monthly probability of reconstructed conception occurrence.
- Integrate continuous climate monitoring into management plans to detect departures from historical rainfall and temperature patterns and to adapt harvest, breeding and habitat actions under climate change.
- Extend findings to other tropical wildlife species facing similar latitude-specific reproductive challenges.

## Introduction

Climate plays a central role in regulating physiological and reproductive processes in mammals, especially in environments where temperature and rainfall exhibit marked seasonal and interannual variability. In ungulates, climatic conditions may influence the timing of conception and parturition by affecting food resources, energetic conditions, and the environmental context in which reproductive activity occurs (Bronson, 2009; Ogutu et al., 2015). In tropical and subtropical regions, changes in temperature and precipitation regimes may alter environmental conditions associated with reproductive timing. In cervids, rainfall variation has been linked to reproductive phenology: reduced rainfall was associated with weaker and delayed rutting activity in Iberian red deer, whereas female conception in chital deer was strongly influenced by rainfall (Kelly et al., 2022; Millán et al., 2021). Understanding how short-term weather and longer-term climatic patterns influence reproductive activity is therefore essential for the conservation and management of wildlife populations in these systems.

White-tailed deer (*Odocoileus virginianus*) occupy most of México and are important to wildlife management, conservation, and sustainable-use programs across the country (Ortega-S. et al., 2011). Mexico encompasses a broad latitudinal and environmental gradient. Mule deer (*Odocoileus hemionus*) occur primarily in northern and northwestern México, whereas white-tailed deer (*Odocoileus virginianus*) has the broadest geographic distribution among Mexican cervids and occurs across most of the country, except for the Baja California Peninsula (Galindo-Leal & Weber, 2005; Weber & Galindo-Leal, 2005). At 16° N, particularly in Chiapas, white-tailed deer have shown a remarkable capacity to adapt to local environmental, climatic, and photoperiodic conditions and are currently part of the conservation program of the Miguel Álvarez del Toro Wildlife Management Unit (UMA ZooMAT). Within Mexican Wildlife Management Units, timely decisions depend on monitoring population composition, population trends, and habitat conditions; reproductive information can complement these management activities.

In temperate cervids, photoperiodic information is transduced through melatonin, which contributes to the seasonal regulation of reproductive endocrine activity. In male white-tailed deer, experimental melatonin administration advanced rut-associated seasonal changes and modified circulating FSH, LH, prolactin, and testosterone profiles (Bubenik et al., 1986; Bubenik 2006). In female sika deer, melatonin treatment altered reproductive hormone profiles and increased super ovulatory responses under assisted-reproduction conditions (Wang et al., 2014). This neuroendocrine pathway contributes to seasonal reproductive regulation in cervids (Ungerfeld, 2015). However, annual variation in day length is modest at 16° N, and its independent contribution to reproductive timing was not evaluated in this study. Under such conditions, temperature, humidity, rainfall, wind, and derived thermal indices may act alongside photoperiod in modulating reproductive activity (Bronson, 2009; Ogutu et al., 2015; Upadhyay et al., 2012).

Climatic variables can influence reproductive activity directly through thermal or water-related stress and indirectly through their effects on resource availability and energetic condition (Bronson, 2009; Ogutu et al., 2015). In seasonally dry tropical forests, rainfall seasonality influences vegetation productivity and phenology, which can affect forage availability for deer (Ortega-S. et al., 2011). Conversely, elevated temperature–humidity conditions can increase THI and impose thermal stress, which in domestic buffaloes has been associated with weaker or shorter estrus expression, altered reproductive hormone profiles, and reduced conception rates (Upadhyay et al., 2012).

Studies in domestic ruminants have shown that high temperature–humidity conditions and heat stress are associated with shortened or silent estrus, altered reproductive rhythms, impaired early embryonic development, and reduced fertility (Molina-Coto, 2017; Upadhyay et al., 2012). In deer, climatic variation has also been associated with reproductive timing, although deer-specific thresholds for THI, solar radiation, or humidity have not been established (Kelly et al., 2022; Millán et al., 2021). In captive *Odocoileus virginianus veraecrucis* from central Veracruz, Pérez Gutiérrez (2014) documented annual variation in fecal progesterone, estradiol, and testosterone metabolites across a single annual cycle, consistent with seasonal reproductive activity. In a seasonally dry tropical forest in northwestern Costa Rica, white-tailed deer reproductive indicators occurred throughout the year but varied seasonally in frequency; rainfall strongly influenced their relative frequency, and the authors proposed that seasonal food-resource availability may help explain these patterns (Fuller et al., 2020). In contrast, little is known about how climate constrains reproduction at low tropical latitudes near 16° N, where photoperiodic variation is limited and rainfall seasonality is pronounced. At the UMA-ZooMAT study site in Chiapas, the climate is tropical wet–dry, with a rainy season from May to October and a dry season from November to April; temperature, relative humidity, and precipitation were therefore included as candidate predictors of reconstructed conception occurrence (Meteoblue AG, 2023). Under these conditions, climatic drivers such as rainfall, soil moisture, solar radiation, wind speed, and evaporative demand may become more important than day length in determining when females come into estrus. At the same time, logistic and ethical constraints mean that long-term monitoring of estrus is rarely feasible, and historical records often consist of birth dates rather than behavioral observations or hormone measurements. As a result, quantitative studies linking multiple climatic predictors to reconstructed conception occurrence in white-tailed deer at low tropical latitudes remain scarce. Previous work has described seasonal reproductive indicators in Costa Rica and reproductive behavior in captive deer in Veracruz but, neither study evaluated a multivariable climatic prediction model of reconstructed conception occurrence (Fuller et al., 2020; Reyes-Rivera et al., 2019).

Long-term management records can support retrospective reconstruction of reproductive timing when estrus is not monitored directly. In this study, we used recorded birth dates and a fixed 200-day gestation interval, consistent with the approximate gestation length reported for white-tailed deer, to derive monthly reconstructed conception dates (Green et al., 2017). These reconstructed conception dates were treated as indirect reproductive indicators rather than direct observations of estrus. When these reconstructed estrus indicators are combined with high-resolution climatic data, it becomes possible to evaluate how short-term fluctuations in temperature, precipitation, solar radiation, wind speed, evaporation, soil moisture, and thermal indices relate to the probability that females are in estrus. Such analyses can provide decision-relevant information for monitoring and adaptive management in Wildlife Management Units, where population and habitat monitoring are needed to support management decisions (Ortega-S. et al., 2011).

Penalized regression techniques provide a flexible and robust framework to analyze these relationships. Logistic regression with L1, L2, or Elastic Net regularization is well suited to settings with many potentially correlated predictors, as it can shrink or set to zero the coefficients of less informative variables while retaining those that contribute most to predictive performance (Friedman et al., 2010). By applying penalized logistic regression to a suite of climatic predictors derived from long-term weather data, it is possible to identify which variables—or combinations of variables—best discriminate between periods with and without estrus, to quantify their relative influence, and to generate probabilistic forecasts of estrus occurrence.

Here, we take advantage of two decades of birth records from a managed population of white-tailed deer at 16° N in southern México and a comprehensive set of climatic variables to evaluate climatic predictors of monthly probability of reconstructed conception occurrence. Specifically, we (1) reconstruct a 21-calendar-year series of estrus indicators from historical birth records at UMA ZooMAT, (2) link these indicators to daily and monthly climatic data describing temperature, precipitation, solar radiation, wind, evaporation, soil temperature, thermal stress, and others, and (3) use penalized logistic regression to identify the most influential climatic predictors of monthly probability of reconstructed conception occurrence at this low-latitude site. By clarifying how short-term weather and broader climatic conditions are associated with reconstructed conception occurrence in this managed tropical population, our study aims to improve understanding of reproductive phenology in white-tailed deer at low latitudes and to contribute evidence relevant to climate-informed management in UMAs and similar systems (Fuller et al., 2020; Ortega-S. et al., 2011).

## Materials and methods

### Study area

The study was conducted at the *Unidad de Manejo para la Conservación de Vida Silvestre Miguel Álvarez del Toro* (UMA-ZooMAT, 111 hectares), located at 16°N on the southern slopes of the Central Depression of Chiapas, México, within the El Zapotal natural reserve in Tuxtla Gutiérrez. The area lies at around 600–650 m a.s.l. and is characterized by sub-evergreen tropical forest (sensu Neotropical seasonal forests), with a mosaic of semi-deciduous and evergreen tree species on steep, forested hillsides. This habitat type represents one of the last remnants of sub-evergreen forest in the central valleys of Chiapas and forms part of a broader landscape originally dominated by tropical dry and semi-humid forests.

The regional climate is tropical wet–dry, with a pronounced rainy season from May to October and a dry season from November to April. Mean annual temperature at ZooMAT is approximately 24–25 °C, and annual rainfall is on the order of 1,800 mm, with most precipitation concentrated in the summer–autumn months. Within this climatic context, UMA-ZooMAT maintains a long-term captive population of white-tailed deer as part of regional ex situ conservation and management programs in southeastern México, providing a unique combination of controlled husbandry conditions and multi-decadal reproductive and climatic records that are particularly suitable for ecological and conservation-relevant analyses.

## Methodology

### Reproductive and climatic data collection

Reproductive data were obtained from official logbooks and internal reports of the UMA-ZooMAT. The monitored population consists of free-ranging white-tailed deer confined within a fenced reserve; no animals were introduced or removed during the study period and management practices remained stable throughout, so that all births can be attributed to the same closed population. Because the reserve covers a large, rugged area with dense vegetation, it is not feasible to maintain an exact census of individuals, to determine the total number of adult females, or to assign births to specific mothers. Instead, newborn fawns are detected opportunistically during systematic ground patrols along established trails and patrol routes. Each detected newborn is recorded with the date and location, and these records are consolidated in the official ZooMAT logbooks. For the present analysis we aggregated all available birth records from 2001 to 2021 into a monthly time series (252 calendar months, January 2001–December 2021), without excluding any observations. Thus, each observation in our models represents one calendar month, rather than an individual birth record, and is characterized by the presence or absence of a reconstructed conception event in the closed UMA population assigned to that month.

Climatic data were obtained from the meteoblue history+ weather archive for a circular domain approximately 30 km in diameter centered on UMA-ZooMAT, within the El Zapotal Natural Reserve, Tuxtla Gutiérrez, Chiapas, Mexico (16.72° N, 93.10° W; WGS 84). UMA-ZooMAT encompasses the entire area used by the deer herd. Hourly historical weather data for 1 January 2001 to 31 December 2021 were downloaded in 2023 and subsequently aggregated into monthly summaries for analysis (meteoblue AG, 2023). The Meteoblue archive is based on numerical weather prediction models and satellite/reanalysis products, providing spatially explicit simulation data with grid resolutions between about 4 and 30 km, and complete, gap-free time series available as hourly or daily aggregates since 1940. According to the provider’s technical documentation and independent evaluations, these simulation datasets are regularly validated against ground stations, show high skill for reconstructing past weather and climate at regional scales, and are particularly suitable for long-term assessments in areas with sparse *in situ* observations. In our case, no nearby weather station provides continuous multi-decadal records for the reserve, so meteoblue data represent a consistent source of high-resolution climatic information covering the entire 2001–2021 study period. From this data we derived monthly summaries of temperature, precipitation, solar radiation, wind speed, evaporation, soil moisture and related indices for the UMA-ZooMAT domain, and used them as predictors in the estrus models described below.

For the study period, historical climatic data were aggregated into monthly summaries and linked to the 252-month series of reconstructed conception occurrence. The monthly analytical dataset comprised the reproductive response (Estro) and 22 climatic predictor columns: TEM (temperature), DGC (growing degree days), PT (precipitation), HR (relative humidity), VV (wind speed), DV (wind direction), DLS (sunshine duration), ROC (shortwave radiation), ROL (longwave radiation), UV (ultraviolet radiation), RDOC (direct shortwave radiation), RDFOC (diffuse shortwave radiation), PMNM (mean sea-level pressure), EVA (evapotranspiration), EP (potential evaporation), ERFAO (FAO reference evapotranspiration), DPV (vapour-pressure deficit), Temperatura.1 (the second temperature column in the source dataset), TEMS (soil temperature), HS (soil moisture), HSDP (plant-available soil moisture) and ITH (temperature–humidity index The ITH was calculated for every monthly record using THI = (1.8T + 32) − (0.55 − 0.0055RH)(1.8T − 26), where T is ambient temperature (°C) and RH is relative humidity (%). Figure 1 displays their calendar-month averages across years. Sunshine duration (DLS) was retained as the monthly mean of hourly sunshine-time values, expressed in minutes of sunshine per hourly interval (0–60 min). These values should not be interpreted as hours of sunshine per day or as astronomical day length. The corresponding mean daily sunshine duration can be expressed in hours by multiplying the monthly DLS value by 24/60.

**Figure 1.**
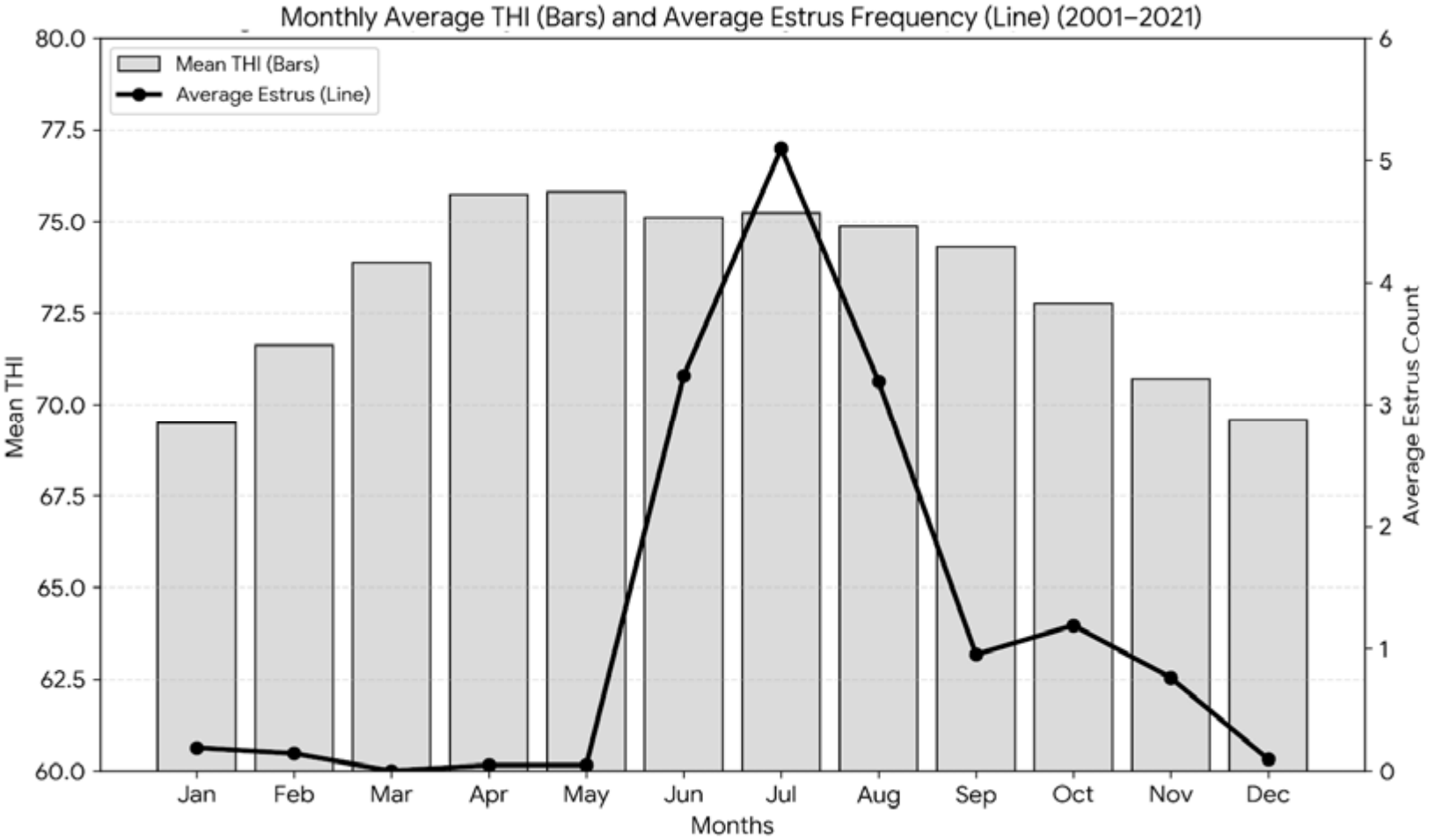
Monthly mean Temperature–Humidity Index (THI) and estrus frequency in white-tailed deer in Chiapas, México (2001–2021). The gray bars show the monthly mean THI, calculated from ambient temperature and relative humidity (left y-axis), and the black solid line shows the average monthly number of estrus events (right y-axis).

## Data processing and statistical analysis

The choice of a fixed gestation length of 200 days to reconstruct estrus from birth records was necessarily approximate, because it was not feasible to monitor individual pregnancies or determine gestation length directly in the free-ranging UMA population. We therefore adopted a single 200-day value that is close to the mean gestation reported for white-tailed deer (typically ∼198–205 days, with most sources indicating ≈200 days) and consistent with previous observations for deer in the region. For each recorded birth date, we subtracted 200 days to approximate the timing of the estrus that led to that pregnancy and then assigned this inferred estrus event to the corresponding calendar month. At the monthly scale we modelled, small individual deviations around 200 days (e.g. a few days shorter or longer) are unlikely to change whether an estrus is assigned to a given month, but we acknowledge that this approach cannot capture pregnancy losses or multiple estrous cycles that did not result in a detected birth.

Months with at least one reconstructed conception event were coded as 0 (estrus present), and months without a reconstructed conception event were coded as 1 (event absent), yielding a binary response variable for each month in the 2001–2021 time series. Reproductive and climatic records were processed as follows. Newborn fawns were detected during routine daily patrols in the reserve and recorded with a specific date; these daily birth records were aggregated into a monthly series from January 2001 to December 2021 (252 months), and all available months in this period were included in the analysis (no records were excluded). Climatic variables from meteoblue were aggregated to daily values and to monthly summaries (means, totals or indices, depending on the variable) for the same 252 months. The resulting analytical dataset thus consisted of one row per calendar month, with a binary estrus indicator (presence/absence of reconstructed estrus) as the response and the set of monthly climatic descriptors as predictors. Because this is a retrospective analysis based on the complete historical archive of ZooMAT and meteoblue for 2001–2021, we did not perform an a priori power calculation; instead, the sample size was defined by the full 252-month series, and our focus was on effect estimation and predictive performance rather than formal hypothesis testing.

We fitted penalized logistic regression models to relate reconstructed conception occurrence to climatic predictors. All 22 continuous climatic variables were retained and standardized as z-scores. Correlation among predictors was addressed through Elastic Net penalization rather than exclusion of variables based on variance inflation factors. During cross-validation, each StandardScaler was fitted only to the training months of its respective fold; the training-derived scaling parameters were then applied to the held-out months.

Exploratory modelling considered L1 (Lasso), L2 (Ridge) and Elastic Net penalization and candidate regularization strengths. The final class-weighted Elastic Net specification used l1_ratio = 0.5 and C = 0.3593813663804626 throughout the definitive analyses. This more strongly regularized value was retained as a reasoned, pragmatic choice after examining exploratory coefficient behavior, shrinkage, model complexity and biological interpretability of the climatic associations. Given 22 potentially correlated predictors and 252 monthly observations, the aim was to constrain coefficient complexity while retaining biologically informative candidate associations. C was not assumed to be a species-specific threshold or a universally optimal hyperparameter; its exploratory choice was not independently validated by nested cross-validation. Predictive performance and coefficient stability were evaluated using repeated stratified five-fold cross-validation (three repetitions; 15 training–validation fits; splitter seed 42).

Across the 15 held-out folds, we summarized accuracy, ROC-AUC, average precision, precision, recall, F1-score, Brier score and log-loss (means and standard deviations). Precision, recall, F1-score and average precision were calculated for the positive statistical class, corresponding to months without reconstructed conception occurrence (coded as 1); the default classification threshold was 0.5. Cross-validation coefficient means and standard deviations on the standardized scale characterized variation between fitted training subsets. To interpret coefficients biologically, their signs were reversed to the occurrence scale because the fitted response was coded 1 = absence and 0 = presence of a reconstructed event. Coefficients were ranked by the absolute value of their cross-validation means.

Definitive analyses used Python, pandas, numpy and scikit-learn for data processing, penalized regression, validation, scaling and metrics (Pedregosa et al., 2011). The accompanying reproducible script includes the single final model specification, cross-validation, bootstrap coefficient summaries and source data for Figures. “Supplement S1 1611 2026.pdf” documents the steps and their interpretation. The descriptive probabilities shown in Figures 2 and 5 are fitted values from a model trained on all 252 months; they are not out-of-fold predictions or an external validation.

**Figure 2.**
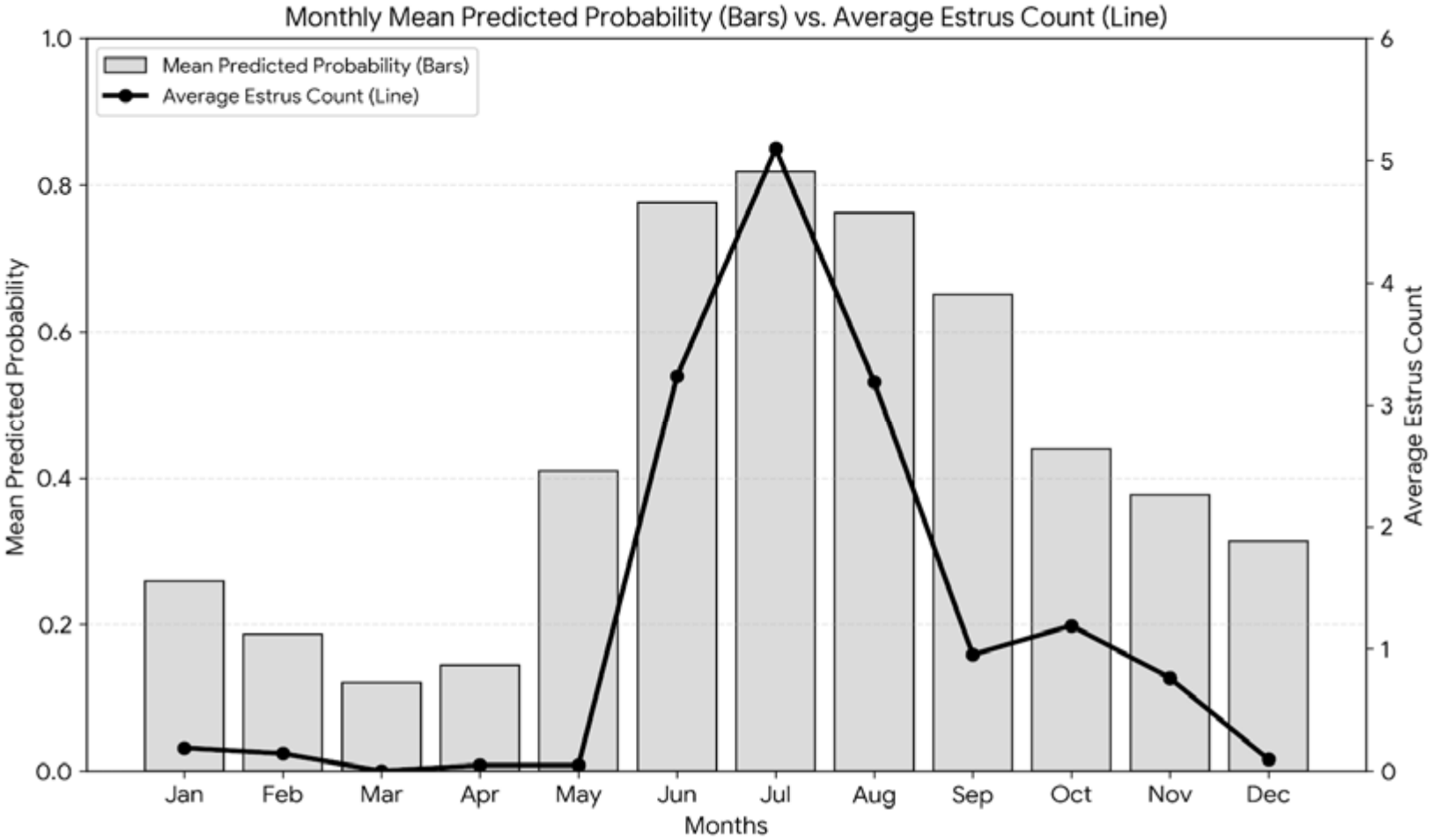
Calendar-month means of full-sample fitted probabilities of reconstructed conception occurrence and recorded reconstructed event counts in white-tailed deer in Chiapas, México (2001–2021). Bars represent the fitted probability of occurrence averaged over 21 observations of each calendar month (left axis); the black line represents the mean monthly Estro count across those 21 years (right axis). Probabilities are descriptive fitted values, not held-out predictions.

Coefficient uncertainty was investigated using 300 non-parametric bootstrap resamples of the 252 monthly observations, drawn with replacement (random seed 42) and refitted using the same Elastic Net specification (l1_ratio = 0.5, C ≈ 0.359381, balanced class weights). The 22 predictors were transformed to a common, full-dataset standardized scale before bootstrap resampling to allow comparable coefficient summaries across samples. Bootstrap means, standard errors (standard deviations across the 300 estimates) and 2.5th–97.5th percentile intervals were calculated separately from the 15-fold cross-validation summaries. These intervals describe coefficient variability under this resampling scheme rather than definitive causal effects, and individual-month bootstrap resampling does not account explicitly for temporal dependence.

## Results

### Reproductive patterns and seasonal reconstructed conception occurrence

Across the 21-calendar-year series (2001–2021), reconstructed conception occurrence was identified in 75 of 252 months (≈29.8%), whereas 177 months (≈70.2%) showed no detectable reconstructed conception occurrence. Reconstructed conception events were not evenly distributed throughout the year. Activity was concentrated in a limited set of months, with extended periods showing no reconstructed estrus.

Daily and monthly climatic patterns during the study period showed the expected seasonality for a tropical dry forest at 16°N, with rainfall and soil moisture peaking during the rainy season and declining sharply in the dry months, while temperature and evaporative demand remained high for extended periods. The monthly descriptive summaries showed seasonal variation in precipitation, soil moisture, temperature–humidity index (THI), wind speed and reconstructed conception counts, with the highest reproductive counts occurring during June–August (Figures 2 – 3).

The highest concentration of reconstructed estrus events occurred during the late rainy season and before the onset of the dry season. In particular, June–August accounted for 242 of the 314 counts recorded in the Estro variable (77.1%), whereas 47 of the 75 months with events (62.7%) occurred during this period, indicating a pronounced peak in reproductive activity in July (Figure 3). Monthly probability of reconstructed conception occurrence remained relatively high in the adjacent months of late rainy season–early dry season, but declined towards mid-dry season (November–January), when reconstructed estrus was infrequent or absent. This pattern is consistent across the two decades of monitoring and is summarized in the monthly estrus series (Figure 2)

**Figure 3.**
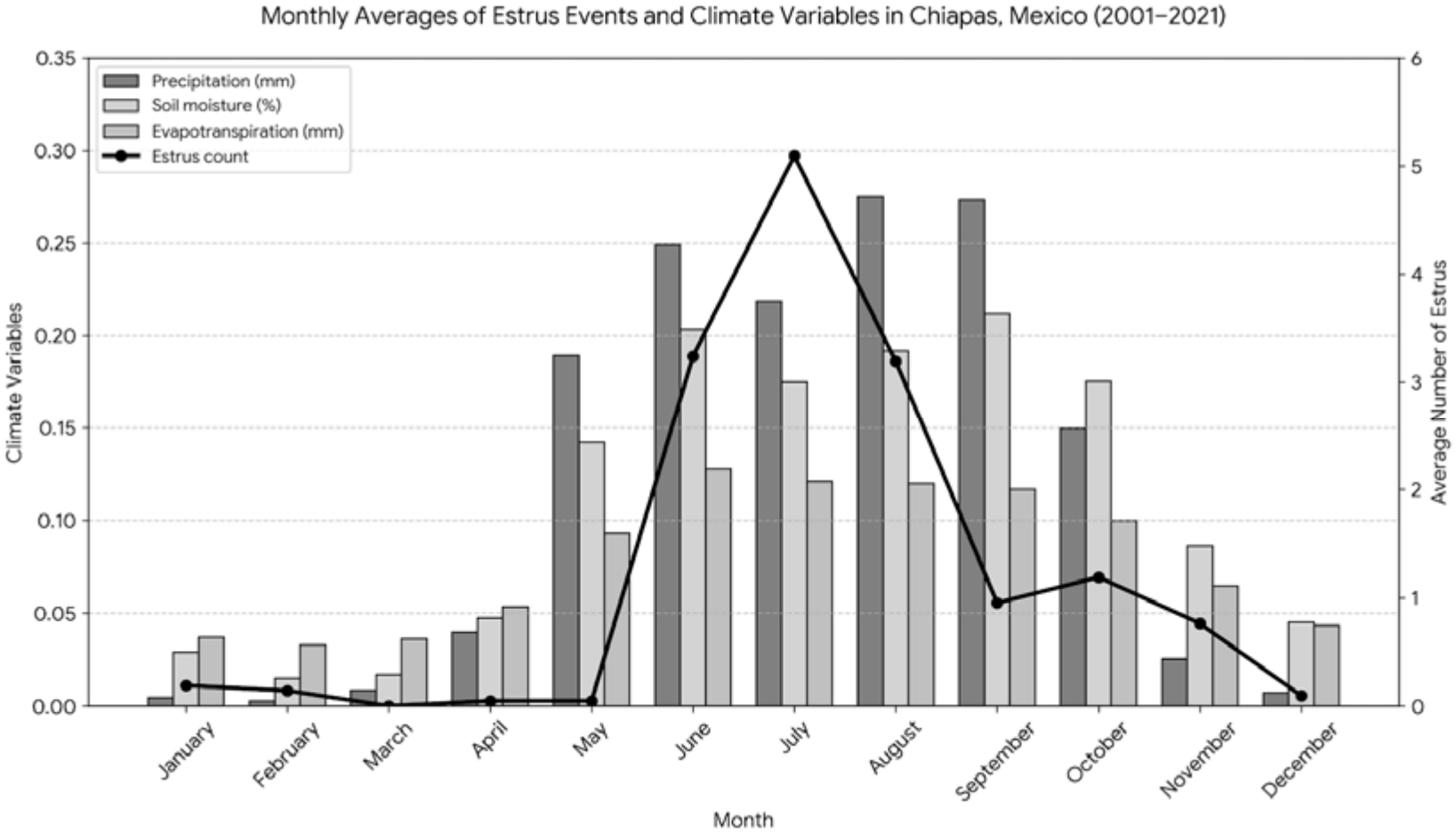
Monthly averages of environmental conditions and reconstructed conception counts in white-tailed deer in Chiapas, México (2001–2021). The bars depict monthly mean values of hourly precipitation (mm per hourly interval), plant-available soil moisture (fractional value), and hourly evapotranspiration (mm per hourly interval), displayed on the left axis; the black line depicts the mean monthly number of reconstructed conception events (right axis). Different environmental variables retain their original units and should not be compared directly as quantities on a common physical scale.

### Importance of climatic predictors

In the final class-weighted Elastic Net model, the largest mean standardized association with the occurrence of reconstructed conception events was negative for wind speed (VV). Sunshine duration (DLS) showed the largest positive association, while potential evaporation (EP) showed a smaller negative association. Wind direction (DV) and diffuse shortwave radiation (RDFOC) also showed positive mean coefficients. These directions are reported on the biological occurrence scale, obtained by reversing the signs of the coefficients fitted for the no-event class (Table 1). They represent conditional statistical associations, not demonstrated environmental causes of reproductive change.

**Table 1.**
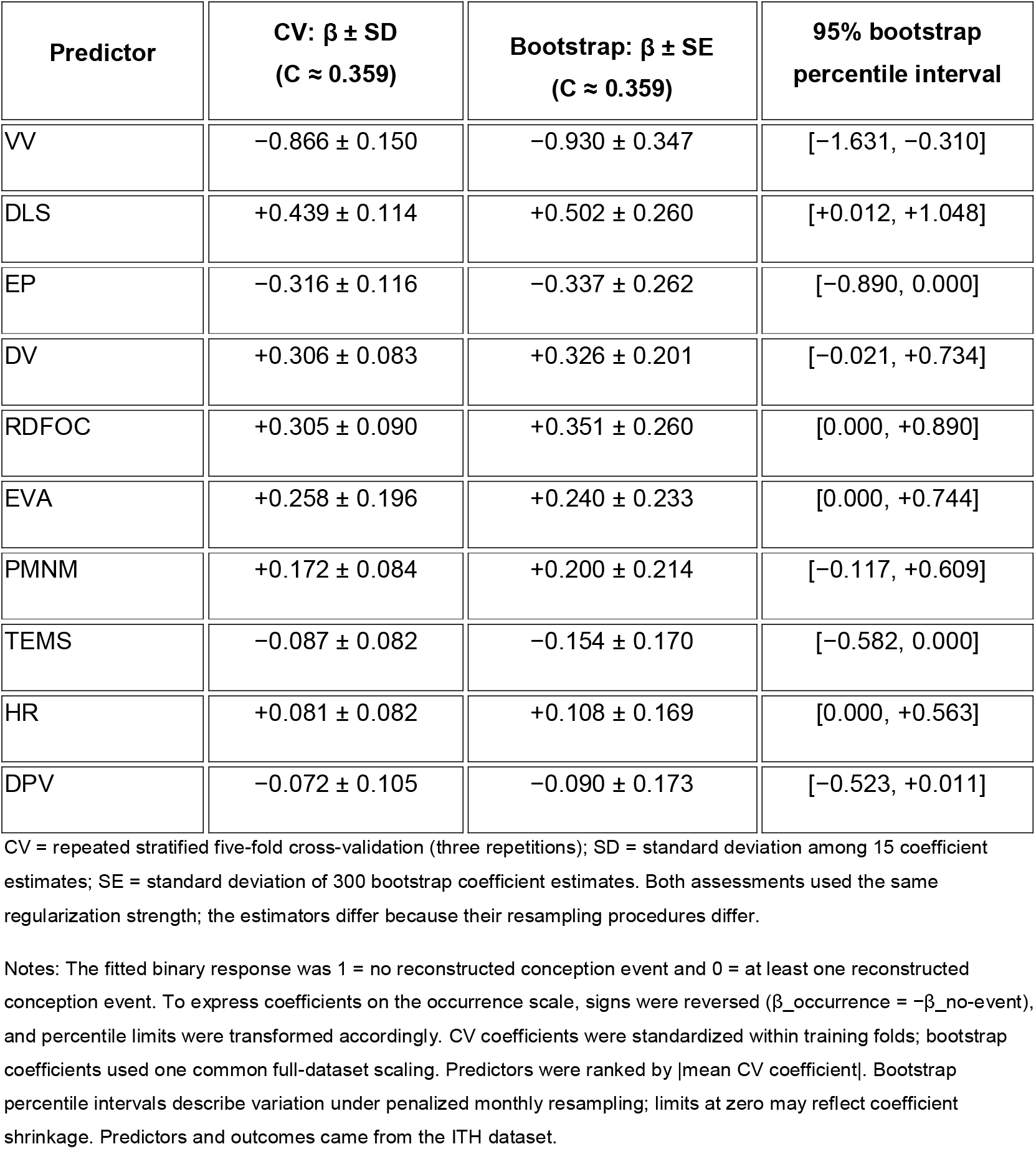
Ten climatic predictors ranked by the absolute mean standardized coefficient from repeated cross-validation of the definitive Elastic Net model (l1_ratio = 0.5, C ≈ 0.359381, balanced class weights) for reconstructed conception occurrence in white-tailed deer at 16° N, Chiapas, Mexico. Cross-validation (CV) estimates are mean ± SD across 15 fits; bootstrap estimates are mean ± SE and 95% percentile intervals across 300 monthly resamples. All coefficients are expressed on the occurrence scale.

| **Predictor** | **CV: β ± SD<br>(C ≈ 0.359)** | **Bootstrap: β ± SE<br>(C ≈ 0.359)** | **95% bootstrap percentile interval** |
|---|---|---|---|
| VV | −0.866 ± 0.150 | −0.930 ± 0.347 | [−1.631, −0.310] |
| DLS | +0.439 ± 0.114 | +0.502 ± 0.260 | [+0.012, +1.048] |
| EP | −0.316 ± 0.116 | −0.337 ± 0.262 | [−0.890, 0.000] |
| DV | +0.306 ± 0.083 | +0.326 ± 0.201 | [−0.021, +0.734] |
| RDFOC | +0.305 ± 0.090 | +0.351 ± 0.260 | [0.000, +0.890] |
| EVA | +0.258 ± 0.196 | +0.240 ± 0.233 | [0.000, +0.744] |
| PMNM | +0.172 ± 0.084 | +0.200 ± 0.214 | [−0.117, +0.609] |
| TEMS | −0.087 ± 0.082 | −0.154 ± 0.170 | [−0.582, 0.000] |
| HR | +0.081 ± 0.082 | +0.108 ± 0.169 | [0.000, +0.563] |
| DPV | −0.072 ± 0.105 | −0.090 ± 0.173 | [−0.523, +0.011] |

CV = repeated stratified five-fold cross-validation (three repetitions); SD = standard deviation among 15 coefficient estimates; SE = standard deviation of 300 bootstrap coefficient estimates. Both assessments used the same regularization strength; the estimators differ because their resampling procedures differ.
Notes: The fitted binary response was 1 = no reconstructed conception event and 0 = at least one reconstructed conception event. To express coefficients on the occurrence scale, signs were reversed (β\_occurrence = −β\_no-event), and percentile limits were transformed accordingly. CV coefficients were standardized within training folds; bootstrap coefficients used one common full-dataset scaling. Predictors were ranked by \|mean CV coefficient\|. Bootstrap percentile intervals describe variation under penalized monthly resampling; limits at zero may reflect coefficient shrinkage. Predictors and outcomes came from the ITH dataset.

Other retained predictors had smaller absolute cross-validation means, including evapotranspiration (EVA), mean sea-level pressure (PMNM), soil temperature (TEMS), relative humidity (HR) and vapour-pressure deficit (DPV). Several bootstrap percentile intervals reached or crossed zero, underscoring uncertainty in weaker individual associations. Soil moisture indices (HS and HSDP) and ultraviolet radiation (UV) were shrunk to zero in the cross-validation coefficient means under the selected regularization strength and should not be described as dominant independent predictors.

Figure 1 compares mean monthly THI with mean monthly counts of reconstructed conception events; THI peaked in April–May, whereas reproductive counts peaked in July. Figure 4 compares the seasonal patterns of wind speed and reconstructed conception counts. Table 1 presents the ten predictors ranked highest by the absolute value of their cross-validation mean coefficient, alongside the corresponding 15-fold coefficient standard deviations and separate bootstrap coefficient means, standard errors and percentile intervals calculated with the same C.

**Figure 4.**
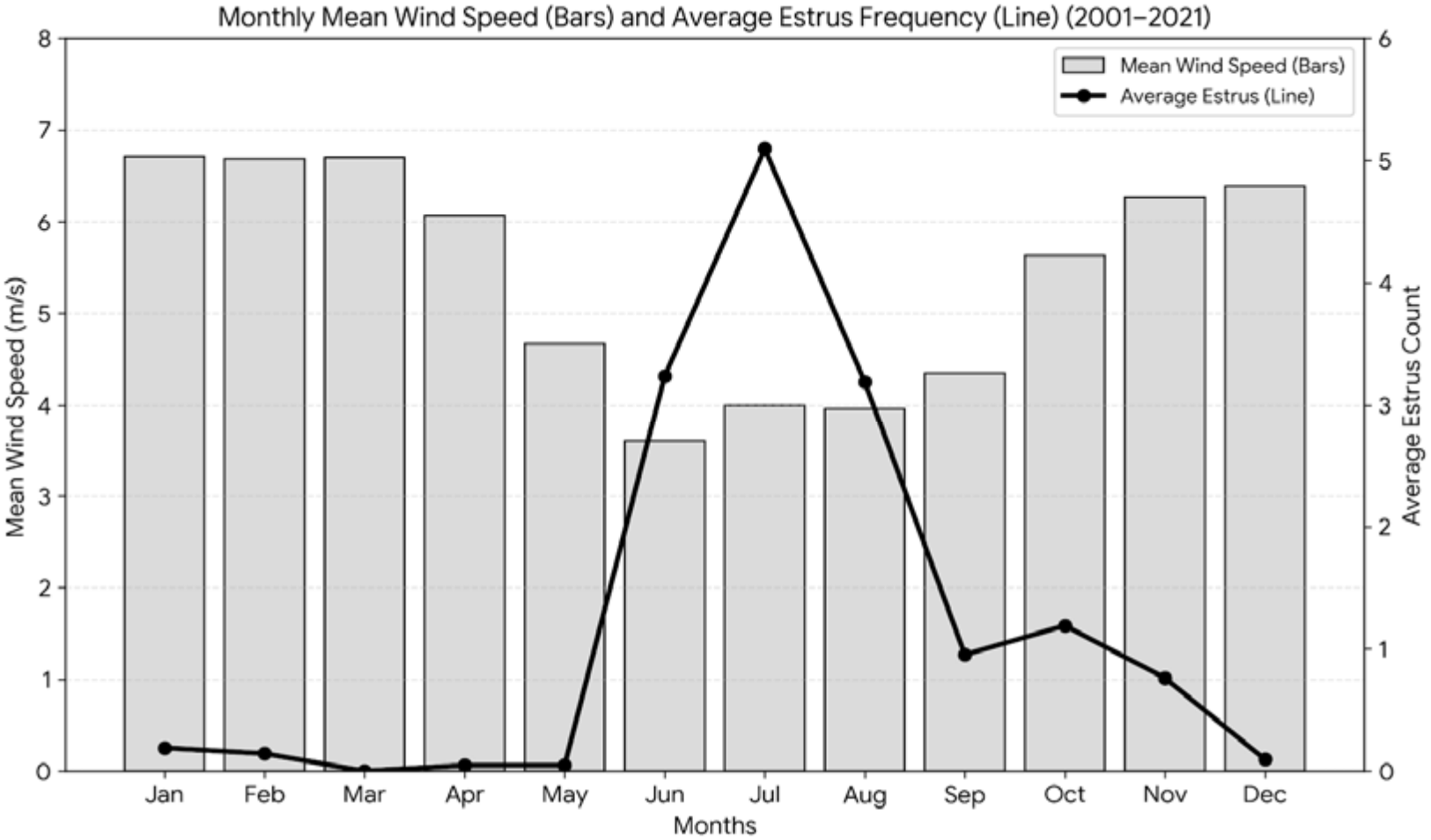
Monthly mean wind speed and estrus frequency in white-tailed deer in Chiapas, México (2001–2021). The gray bars show the monthly mean wind speed (m s⁻¹) (left y-axis), and the black solid line shows the average monthly number of estrus events (right y-axis).

**Figure 5.**
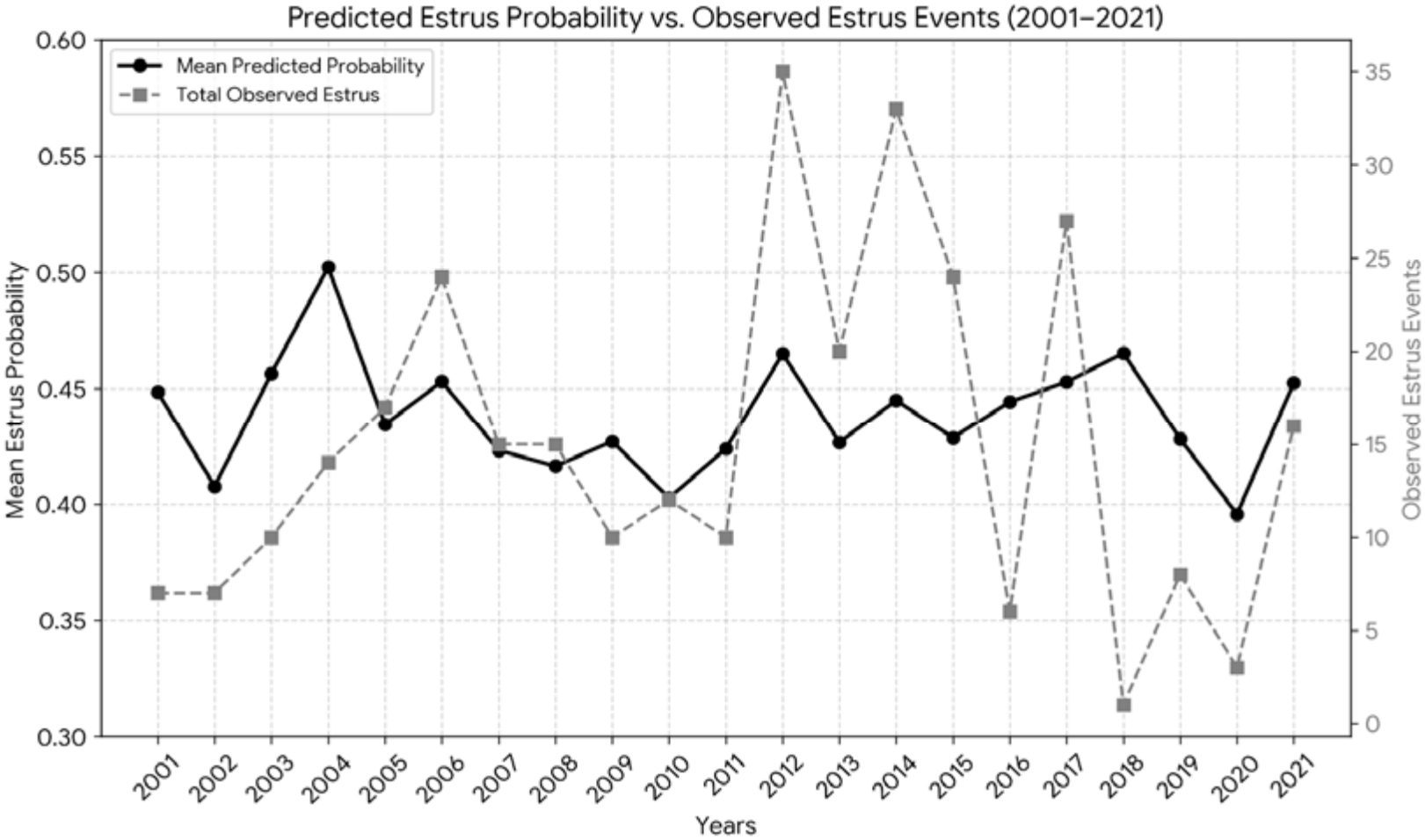
Annual means of full-sample fitted monthly probabilities of reconstructed conception occurrence and annual reconstructed event totals in white-tailed deer in Chiapas, México (2001–2021). The black solid line gives the mean fitted occurrence probability across the 12 months of each year (left axis); the grey dashed line gives the annual sum of the original monthly Estro counts (right axis). These fitted probabilities are not an external forecasting evaluation.

### Model performance and robustness

The definitive Elastic Net specification was evaluated on the 252 monthly records by repeated stratified five-fold cross-validation (three repetitions, 15 held-out evaluations). All 22 predictors were retained, with standardization fitted within each training fold. Preliminary Lasso and Ridge exploration informed the choice of an interpretable regularized model, but the quantitative predictive metrics reported here describe only the final Elastic Net specification with C ≈ 0.359381.

With C ≈ 0.359381, mean internal cross-validation ROC-AUC was 0.804 (SD 0.076), accuracy was 0.744 (SD 0.052), and mean Brier score was 0.180 (SD 0.029). At a threshold of 0.5, precision was 0.877 and recall was 0.746 for the no-event class (coded as 1). Average precision for that class was 0.890, and mean log-loss was 0.543. The coefficients varied among training partitions (Table 1), while separate bootstrap resampling characterized their sensitivity to sample composition (Supplement S1 1611 2026.pdf). Figure 2 shows fitted probabilities averaged by calendar month alongside mean monthly Estro counts, with both series peaking in July. Figure 5 displays mean fitted probability by year and annual sums of original Estro counts; these series show limited correspondence in interannual variation. Because both figures use a model fitted to all 252 observations, they describe the study period and do not provide independent predictive validation.

Detailed metrics for the 15 cross-validation evaluations, all 22 standardized coefficient summaries, and the figure source data are provided in the accompanying analysis outputs. “Supplement S1 1611 2026.pdf” describes their estimation and interpretation.

## Discussion

### Main findings in the context of deer reproductive ecology

Based on reconstructed conception dates, events were represented in most calendar months across the 2001–2021 series, although their frequency was strongly seasonal. March was the only calendar month without a reconstructed event in the pooled series. This broader, but still seasonal, reproductive window contrasts with female white-tailed deer in central Illinois, where estrus and mating are concentrated from October to December and parturition follows from May to July (Green et al., 2017). Within this generally extended breeding season, estrus was concentrated in the late rainy season and early dry season, coinciding with periods of relatively favorable climatic conditions. These findings are broadly comparable to work from low-latitude systems in which white-tailed deer reproductive indicators occurred throughout the year but varied seasonally with rainfall patterns, while rainfall also influenced reproductive timing in other equatorial ungulates (Fuller et al., 2020; Ogutu et al., 2015).

### Comparisons with other deer and ungulates

Compared with the concentrated autumn breeding reported for female white-tailed deer in temperate North America (Green et al., 2017), our results suggest a broader, although still seasonal, distribution of reconstructed conception events in this managed low-latitude population. This interpretation is consistent with observations from a seasonally dry tropical forest in Costa Rica, where white-tailed deer reproductive indicators occurred throughout the year but varied seasonally in frequency (Fuller et al., 2020). However, reproductive patterns should not be generalized across tropical populations: captive *O. v. veraecrucis* from central Veracruz showed annual fecal steroid patterns consistent with seasonal reproductive activity (Pérez Gutiérrez, 2014). Studies of *O. v. veraecrucis* and other white-tailed deer populations at intermediate latitudes have documented variable relationships between rainfall regimes and reproductive activity, including cases where high precipitation coincides with reduced reproduction (Reyes-Rivera et al., 2019). Similar context-dependent climatic associations have been reported in cervids. Reduced rainfall was associated with weaker and delayed rutting activity in Iberian red deer, whereas female conception in chital deer was strongly influenced by rainfall, indicating that the direction and strength of climatic associations with reproduction may differ among species and local environments (Kelly et al., 2022; Millán et al., 2021).

In seasonally dry tropical forests, rainfall seasonality influences primary productivity and vegetation phenology, thereby affecting the availability of forage and cover for deer (Ortega-S. et al., 2011). In our dataset, reconstructed conception months were more frequent under wetter conditions; this association should not be interpreted as direct evidence of a causal physiological effect. In other regions or populations, the relationship with rainfall may be non-linear: insufficient, excessive, or poorly timed rainfall can alter forage quantity or quality and shift the seasonal distribution of reproductive indicators. Such context-dependent responses may help explain contrasting reproductive patterns reported across deer and other ungulates (Fuller et al., 2020; Kelly et al., 2022; Ogutu et al., 2015). Thus, the positive interaction between moisture-related variables and estrus that we observe should be interpreted within the specific context of a tropical dry forest system under managed conditions.

### Climatic drivers, THI and mechanistic interpretation

The principal penalized associations were negative for wind speed and potential evaporation and positive for sunshine duration and diffuse shortwave radiation. Evapotranspiration also had a positive mean coefficient, but with greater bootstrap uncertainty. These associations may reflect combinations of seasonal climate, resource availability and environmental conditions; the analysis cannot determine whether the climatic predictors act through nutritional, behavioral or endocrine pathways. Because forage availability, body condition, hydration and endocrine status were not measured directly, the mechanisms remain hypotheses requiring independent study (Bronson, 2009; Ogutu et al., 2015).

The descriptive monthly THI profile and reconstructed conception counts exhibited different seasonal peaks (Figure 1). This comparison does not establish a non-linear THI response or a thermal-stress threshold in white-tailed deer, although evidence from domestic buffaloes indicates that elevated thermal–humidity load can impair estrus expression and conception (Upadhyay et al., 2012). Reduced fertility under elevated THI has been documented in buffalo and dairy cattle, supporting the more general inference that thermal stress can constrain reproduction (Dash et al., 2016). However, this evidence is indirect, derived from other species and production systems. In the absence of direct physiological measurements in our deer population, we interpret the THI results cautiously: the descriptive comparison alone cannot determine whether thermal stress constrains reconstructed conception occurrence or establish species-specific THI thresholds for white-tailed deer.

Taken together, the results indicate that reconstructed conception occurrence at 16° N is associated with multiple climatic variables rather than a single measured environmental factor. Higher sunshine duration and diffuse radiation and lower wind speed and potential evaporation were associated with higher fitted occurrence probabilities under the selected model, but these conditional associations do not establish causal promotion or suppression of reproductive activity. Astronomical photoperiod was not included as an explicit predictor, and its independent contribution cannot be determined.

### Model performance, novelty and methodological contribution

Methodologically, this study illustrates the complementary value of penalized regression, repeated cross-validation and bootstrap resampling when relating a comparatively large set of correlated climatic variables to monthly reconstructed reproductive records. Elastic Net provided coefficient shrinkage and a tractable exploratory ranking; held-out folds characterized internal discrimination; bootstrap resampling described the sensitivity of coefficient estimates to variation in the monthly sample. These procedures address different questions and neither replaces mechanistic biological validation nor demonstrates external forecasting accuracy (Pedregosa et al., 2011).

The study extends descriptive research on deer reproductive seasonality by using an explicitly probabilistic, multivariable framework for reconstructed conception occurrence (Fuller et al., 2020; Ogutu et al., 2015). Penalization was used to mitigate, not eliminate, overfitting risk in the presence of correlated predictors (Friedman et al., 2010). The decision to retain C ≈ 0.359381 followed exploratory inspection of statistical results and biological interpretability, rather than a species-specific prior or an independently optimized selection rule. The combined cross-validation and bootstrap results offer a reproducible basis for ranking candidate climatic associations and generating hypotheses for future reproductive monitoring.

This combination of long-term data, fine-scale climate information and penalized modelling provides a template that could potentially be adapted to other tropical ungulates and management settings, provided similarly rich datasets are available.

### Limitations and future directions

Several limitations of our study should be acknowledged. First, the analysis is based on a single population managed within an UMA/Zoo setting, rather than on completely free-ranging wild herds. Management practices, resource provisioning, and habitat interventions may differ from those in fully wild populations; therefore, climate–reproduction associations observed in this managed population should not be extrapolated directly to free-ranging deer. Second, conception timing was reconstructed from recorded birth dates using a fixed 200-day gestation interval.

Although this duration is consistent with the average gestation length reported for white-tailed deer (Green et al., 2017), using a single fixed value introduces uncertainty in assigning events to calendar months. Because the reconstruction began from recorded births, it captures only pregnancies that resulted in a detected fawn and cannot identify unsuccessful conceptions, early pregnancy losses, or estrous cycles that did not lead to a recorded birth. Although small deviations around 200 days are unlikely to change the monthly classification of estrus at the temporal resolution used here, finer-scale reproductive dynamics remain unresolved.

Third, climatic data came from meteoblue modelled/interpolated products rather than on-site stations (Meteoblue AG, 2023), so microclimatic conditions experienced by the animals may differ from grid-level estimates. Predictive performance was assessed only by randomly partitioned internal cross-validation after exploratory selection of the regularization strength; there was no independent external dataset, nested hyperparameter-selection validation or time-blocked evaluation. In addition, the bootstrap sampled individual months and did not preserve serial correlation or within-year clustering. Its percentile intervals therefore describe sensitivity under that resampling procedure and should not be interpreted as definitive causal or temporally robust confidence statements. Model extrapolation to new periods, future climates or other populations requires independent validation.

Future work should aim to validate and extend these findings by applying similar modelling frameworks to other UMAs and, where possible, to free-ranging populations, by exploring alternative gestation windows and estrus reconstruction strategies, and by incorporating additional non-climatic predictors such as nutritional condition, population density and specific management interventions.

### Bridge to management implications

Despite these limitations, our results provide a coherent picture of how short-term climatic variability shapes monthly probability of reconstructed conception occurrence in a low-latitude white-tailed deer population. The identification of climate-associated seasonal windows with higher predicted probabilities of reconstructed conception occurrence may support climate-sensitive monitoring and adaptive management in UMAs, including the timing of husbandry, habitat, and water-management actions, provided that these applications are evaluated locally (Ortega-S. et al., 2011). In the following section (Implications for conservation), we translate these insights into concrete recommendations for wildlife managers and UMA operators facing increasing climatic variability and change.

Taken together, the findings identify wind speed, sunshine duration, potential evaporation and diffuse shortwave radiation as prominent candidate climatic associations with reconstructed conception occurrence in this managed low-latitude population. The relative importance of astronomical photoperiod could not be determined because day length was not modelled explicitly. The data Elastic Net framework combines exploratory coefficient selection, internal cross-validation and bootstrap variability to inform testable biological hypotheses. The seasonal windows identified may guide monitoring priorities, but they do not establish optimal breeding schedules or reliable predictions in new populations without additional validation.

## Implications for conservation

### Strategies based on environmental factors

Our results indicate that reconstructed conception occurrence in this low-latitude white-tailed deer population is strongly associated with moisture-related conditions, and is reduced under very dry, windy and thermally stressful conditions. In our 21-calendar-year dataset, months with reconstructed estrus tended to coincide with periods of higher rainfall and plant-available soil moisture (Figure 3). This suggests that, in dry years or prolonged dry spells, maintaining reliable water sources and microhabitats with good moisture retention and cover (e.g. riparian patches, shaded areas) could partially compensate for the lack of rainfall and help sustain reproductive activity. Management actions that conserve or restore vegetation structure and soil properties that retain moisture are therefore likely to have direct benefits for the reproductive performance of white-tailed deer in tropical dry forest systems.

### Optimization of management in wildlife management units (UMAs)

In UMAs such as UMA-ZooMAT, reproductive management can be optimized by aligning interventions with the seasonal windows of high monthly probability of reconstructed conception occurrence identified by our analysis. Over two decades, the highest concentration of reconstructed conception occurrence and modelled monthly probability of reconstructed conception occurrence occurred during the late rainy season and early dry season, particularly in July and September, with additional activity in adjacent months. This supports scheduling key management actions—such as the formation of breeding groups, controlled mating, or targeted nutritional supplementation—during these months, while avoiding disruptive activities (e.g. captures, translocations, intensive handling) when monthly probability of reconstructed conception occurrence is lowest and climatic stress is highest. By explicitly basing these decisions on long-term data and modelled estrus probabilities rather than on intuition alone, UMA managers can improve the efficiency and predictability of reproductive outputs.

### Application of the predictive model

The penalized logistic regression model developed here translates long-term climatic records into monthly estrus probabilities, offering a practical tool for planning. From a management perspective, applying the model requires only standard daily or monthly climate data (e.g. temperature, precipitation, humidity, wind and radiation) for the area of interest. Using the analysis scripts provided as supplementary material, managers or technical staff can input recent or projected climate data to obtain monthly probability of reconstructed conception occurrence estimates for each month, and then use these estimates to schedule management actions when the predicted probability exceeds typical baseline values for the site. The analytical framework is transparent and reproducible, and could potentially be adapted to other deer populations or ungulate species where comparable long-term reproductive and climatic datasets are available, although such applications would require careful recalibration and validation.

### Conservation under climate change

Climate change is expected to alter rainfall regimes, temperature extremes, humidity patterns and wind fields in many tropical regions. Because our model links monthly probability of reconstructed conception occurrence to a combination of moisture, radiation, wind and thermal conditions, it offers a way to “climate-proof” aspects of reproductive management. By comparing projected or observed climatic conditions in a given year with the historical 2001–2021 baseline, managers can identify years or seasons in which conditions diverge substantially from those associated with high monthly probability of reconstructed conception occurrence, adjust expectations of reproductive output for UMAs, and develop adaptive responses. These may include increasing monitoring effort in climatically anomalous years, adjusting harvest quotas, or implementing additional habitat and water management measures to buffer the impacts of extreme droughts or heat waves on reproduction.

### Ecological and regional relevance

White-tailed deer are both key herbivores and prey in Neotropical ecosystems, and their reproductive performance has cascading effects on plant communities and predator populations. In regions where hunting, habitat change and climate variability are simultaneously affecting deer populations, understanding how short-term climatic fluctuations influence estrus can inform decisions that support both sustainable use and ecosystem functioning. Although our analytical framework was developed for a single managed population, it potentially provides a template for integrating climatic and reproductive data in other tropical deer or ungulate systems, provided that comparable long-term datasets are available and that local conditions are explicitly considered. Used in this way, climate-informed reproductive models can help align management and conservation strategies with the environmental realities of a warming and increasingly variable climate.

## Notes on contributions

Óscar Domínguez-Galdámez (doctoral student, College of Postgraduates, Campus Tabasco, México), Dr. Said Cadena-Villegas (College of Postgraduates, Campus Tabasco, México), and Dr. Paula Mendoza-Nazar (Instituto Tecnológico Superior de Tantoyuca, TecNM, México) conceived and designed the study and compiled the dataset. Dr. Luis Manuel Vargas-Villamil (College of Postgraduates, Campus Tabasco, México) supervised the analysis, contributed to model development and interpretation, and prepared the final version of the manuscript. Dr. Said Cadena-Villegas, Dr. César Cortez-Romero (College of Postgraduates, Campus San Luis Potosí, México), Dr. Jesús Ramos-Juárez, and Dr. Roberto de la Rosa-Santamaría (College of Postgraduates, Campus Tabasco, México) contributed to data interpretation and manuscript revisions. All authors approved the final manuscript and agreed to its submission.

## Ethics statement

This study was based exclusively on retrospective analysis of historical reproductive records from white-tailed deer (*Odocoileus virginianus*) maintained at UMA-ZooMAT, Chiapas, México, and corresponding climatic data for the period 2001–2021. No animals were captured, handled, experimentally manipulated, or subjected to additional procedures for the purposes of this research. Therefore, approval from an Institutional Animal Care and Use Committee (IACUC) was not required for this retrospective, non-interventional study.

## Supplementary Material and Data and Code Availability

All supplementary materials, analytical data, Python scripts, and computational results supporting this study have been deposited in the Figshare repository (https://doi.org/10.6084/m9.figshare.35443633). The repository includes Supplement S1 1611 2026, which provides a detailed description of the statistical modelling procedures, including the binary response definition, Elastic Net model specification, regularization parameter selection, repeated stratified cross-validation, bootstrap resampling, coefficient interpretation, performance assessment, and methodological limitations. The analytical dataset, DatosCrudosOscar_ITH.xlsx, contains 252 monthly observations covering 2001–2021, including reconstructed conception-event records and 22 climatic predictors. The dataset incorporates the temperature–humidity index (ITH) used in the definitive statistical analysis.

The Python script ElasticNet_analysis_A2_1611_2026.py provides the reproducible computational implementation of the final Elastic Net model, including repeated stratified five-fold cross-validation (three repetitions), 300 bootstrap resamples, coefficient estimation, and descriptive fitted probabilities. The accompanying README.md describes the dataset, analytical procedures, software requirements, execution instructions, expected results, and limitations. The requirements.txt file specifies the Python package versions used for reproducibility.

The repository also contains six computational output files: CV_summary_metrics.csv and CV_fold_metrics.csv, which provide summary and individual cross-validation results; Table1_ElasticNet_coefficients.csv and ElasticNet_all_22_coefficients.csv, containing coefficient estimates and uncertainty measures for the ten highest-ranked predictors and all 22 climatic variables, respectively; and Figure2_monthly_fitted_probabilities.csv and Figure5_annual_fitted_probabilities.csv, providing the numerical data underlying the monthly and annual probability summaries presented in Figures 2 and 5.

The Python script reproduces the definitive statistical analysis from the monthly dataset. The original compilation of reproductive records and aggregation of hourly climatic observations are described in the manuscript but are not reconstructed by this script. The fitted probabilities presented in Figures 2 and 5 are descriptive estimates obtained from the complete analytical dataset and do not constitute independent predictive validation.

These materials are provided to facilitate transparency, computational reproducibility, independent verification of the reported statistical results, and future applications of the analytical framework to ecological and reproductive studies.

### Declaration of IA use

During the preparation of this manuscript, the authors used ChatGPT (OpenAI) as an assistive tool to improve English writing, review the presentation of statistical methods, and support the development, revision, and documentation of Python analysis scripts. AI assistance was also used during the examination of the analytical workflow, including the identification and correction of data-processing inconsistencies and the verification of computational results. The resulting scripts were executed using the dataset, and their numerical outputs were checked for consistency with the results reported in the manuscript, tables, figures, and supplementary material. All decisions concerning data correction, model specification, statistical interpretation, and biological conclusions were reviewed and approved by the authors, who assume full responsibility for the scientific content, accuracy, and reproducibility of the study.

The figures presented in this manuscript were produced as scientific data visualizations using conventional statistical and graphical software, based on the original climatic and reproductive data and the results of the statistical analyses. ChatGPT (OpenAI) provided assistance in developing and reviewing computational code and improving the graphical presentation of results. No generative AI image-generation tools were used to create synthetic illustrations or fabricate graphical content. The authors reviewed the figures and verified their consistency with the underlying data, statistical outputs, and reported results. All responsibility for the accuracy, integrity, and scientific interpretation of the figures rests with the authors.

